# Ligation of Wall Teichoic Acids into the *Staphylococcus aureus* cell envelope, and the role of TcaA

**DOI:** 10.64898/2026.12.09.772542

**Authors:** Samuel Fenn, Nathan Palk, Ruth C. Massey

**Author notes:** Authors contributed equally – joint-first authorship (Samuel Fenn, Nathan Palk).

## Abstract

*Staphylococcus aureus* relies on a complex cell envelope containing peptidoglycan (PG) and wall teichoic acids (WTA) that are essential for structural integrity, antimicrobial resistance, and virulence. While WTA ligation to PG is traditionally attributed to the LytR-CpsA-Psr (LCP) enzyme family, loss of the TcaA protein also reduces WTA incorporation through an unknown mechanism, impairing pathogenicity. Here, we show that TcaA promotes WTA ligation independently of LCP enzymes. Protein interaction and binding assays demonstrate that TcaA binds both PG and WTA and associates with late-stage WTA/PG biosynthetic machinery, including Tar enzymes, LCPs, and penicillin-binding proteins. Structural modelling and mutagenesis identified a magnesium-binding pocket (Asn104, Asp107, Glu110, Phe216) required for function. Recombinant TcaA displays magnesium-dependent pyrophosphatase activity that is markedly reduced by mutations in this pocket. Importantly, although an *lcpABC* triple mutant retains residual envelope WTA, deletion of *tcaA* in an LCP-null background completely abolishes WTA ligation and intensifies cell-wall stress responses. These findings identify TcaA as an LCP-independent pyrophosphatase required for WTA ligation and a potential narrow-spectrum antimicrobial target.

## INTRODUCTION

*Staphylococcus aureus* infections are a global health concern estimated to cause over 1.1 million deaths annually (1). This opportunistic pathogen colonises and invades multiple host sites including the bloodstream, wounds, respiratory system, anterior nares, urinary tract, and bone (2). To adapt to each of these environments *S. aureus* undergoes structural and metabolic modifications, promoting immune evasion and antimicrobial tolerance, complicating treatment (2,3). Central to the ability of *S. aureus* to persist and adapt to these host environments is the cell envelope. The Gram-positive cell envelope is a complex multi-layered structure consisting of highly crosslinked layers of peptidoglycan (PG), and phosphate-rich glycopolymers bound to the cytoplasmic membrane (lipoteichoic acid) or covalently attached to peptidoglycan (wall teichoic acid) (4,5). This structure is critical to all aspects of the *S. aureus* lifestyle as it provides mechanical support preventing lysis, facilitates the uptake of nutrients and release of waste products, promotes retention of essential ions, and regulates diverse virulence associated traits such as toxicity, environmental sensing, adhesion, biofilm formation, and immune evasion(4–10). As such an attractive target for novel therapeutic development we need to fully understand its biogenesis.

Wall teichoic acids (WTA) are highly variable PG attached polymers which play multiple roles in the Gram-positive cell envelope. *S. aureus* WTA in an anionic polymer consisting of between 40-60 repeating units of polyribitol phosphate anchored to PG through a linkage unit consisting of N-acetylmannosamine, N-acetylglucosamine, and 2-3 glycerol phosphate repeats(11,12). Ligation of WTA to PG is catalysed by the LytR-CpsA-Psr (LCP) family, with these enzymes requiring both pyrophosphatase and phosphotransferase activities to mediate attachment (13,14). Pyrophosphatase activity liberates WTA from the lipid-linked membrane carrier through cleavage of a diphosphate linkage (15,16). The remaining phosphate is then used to ligate WTA to the C6 residue of N-acetylmuramic acid of PG in a phosphotransferase reaction (14,17). Depletion of WTA from the cell envelope has pleiotropic effects on *S. aureus* physiology, leading to altered growth kinetics, aberrant cell division, increased β-lactam susceptibility, reduced biofilm formation, and decreased attachment/toxicity in tissue culture and *in vivo* models (7–9,13). This makes WTA biosynthesis an attractive target for development of novel antimicrobials against Gram positive pathogens.

Previously research conducted in our group identified TcaA as a novel player in *S. aureus* WTA ligation (18). Loss of TcaA is associated with increased resistance to glycopeptides and host cationic antimicrobial peptides, accompanied by a concomitant decrease in β-lactam resistance (19,20). Our previous findings highlighted that deletion of TcaA results in reduced WTA incorporation into the cell envelope, compromising PG cross-linking, and rendering *S. aureus* more susceptible to β-lactams. The molecular function of TcaA in this process was not explored, however the phenotypes associated with loss of *tcaA* are reminiscent of strains lacking WTA (13,21). In this work we demonstrate that TcaA contributes to *S. aureus* WTA ligation independent of the classically described LCP enzymes. TcaA binds both PG/WTA and possesses Mg-dependent pyrophosphatase activity, with induction of *tcaA* in an LCP-null background partially restoring WTA ligation to PG. This suggests that TcaA is a previously unidentified WTA ligase, contributing further detail to the complex picture of cell envelope biogenesis by *S. aureus*.

## RESULTS

### TcaA interacts with late-stage wall teichoic acid and peptidoglycan synthetic machinery

Our previous work demonstrated that in the absence of TcaA, there is a decrease in *S. aureus* WTA ligation to PG (18). To understand how TcaA could be involved in this, we sought to identify protein interaction partners. Site-directed mutagenesis was used to add a FLAG tag to *tcaA* in the pRMC2 vector at either the N- or C-terminus (FLAG-*tcaA* or *tcaA*-FLAG, respectively), allowing for inducible expression of each construct. We then used a co-immunoprecipitation (co-IP) with α-FLAG beads to capture TcaA and interaction partners from whole cell lysates. Mass spectrometry (LC-MS/MS) was performed on elution fractions and an abundance ratio calculated by comparing the abundance of each protein to its abundance in a negative control of whole cell lysates from a *tcaA:tn* mutant with the empty pRMC2. Several proteins directly involved in WTA biosynthesis were identified as significant hits, including TarK, TarL, LcpC, TarH, TarF and TarG (Fig. 1A&B; Supplementary Table 1). Additionally, all the penicillin binding proteins in *S. aureus* JE2 (PBP1, PBP2, PBP2a, PBP3 and PBP4) were also identified. Several were also involved in lipoteichoic acid biosynthesis, such as FtsH, LtaS, LtaA and DltD. Given that WTA, LTA and PG biosynthesis is coordinated with cell division (22), it was unsurprising to see a significant number of proteins with a function in cell division, including EzrA, GpsB, FtsK, DivlB, DivlC and FtsL (Fig. 1A&B; Supplementary Table 1).

**Figure 1.**
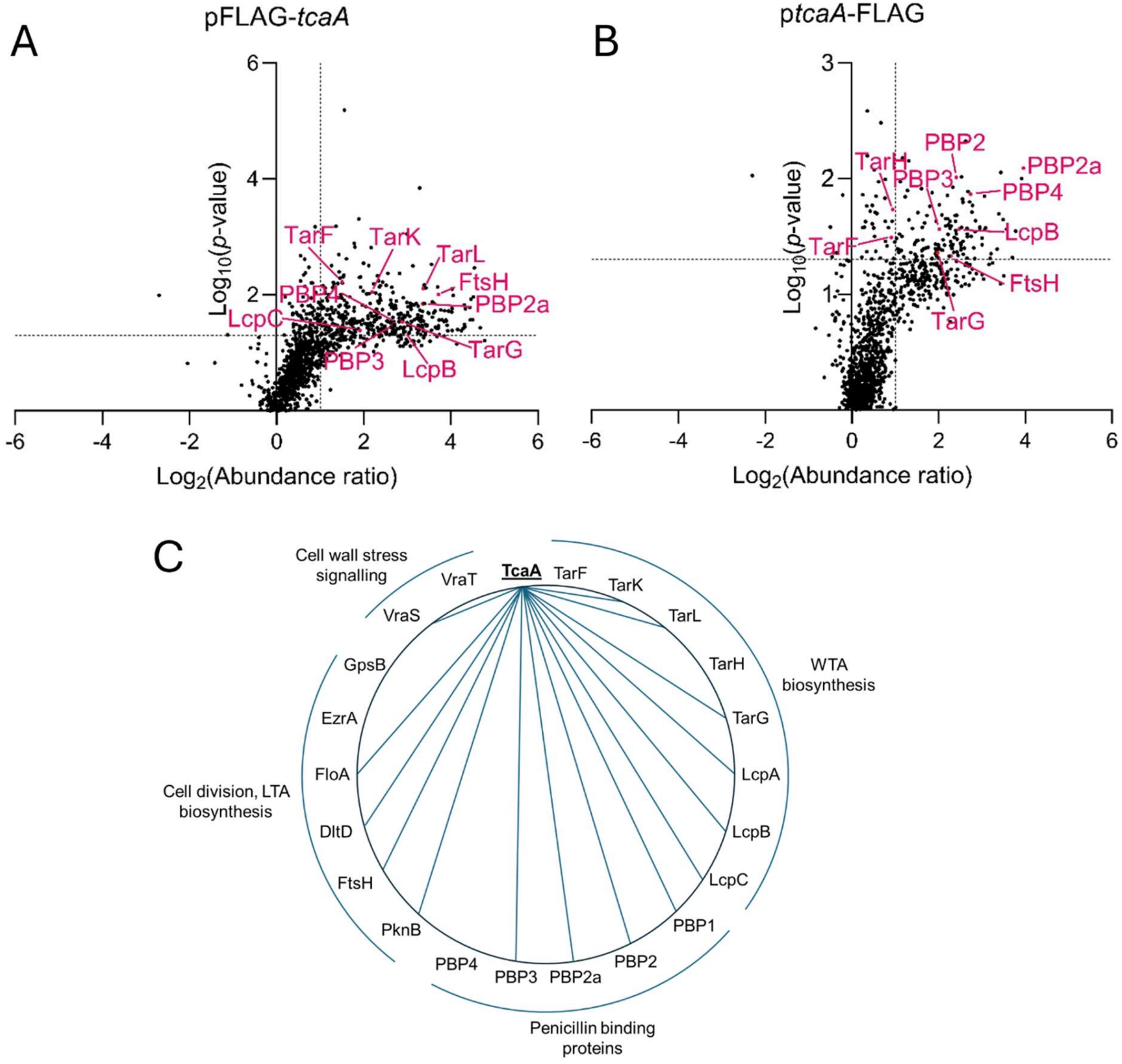
TcaA interacts with proteins involved in wall teichoic acid and peptidoglycan biosynthesis. (A & B) Volcano plots showing the proteins that co-immunoprecipitated alongside TcaA with the FLAG tag on either terminus. (C) Summary of protein:protein interactions confirmed from the co-IP experiment by BACTH. Statistical significance for co-IP experiments was determined using a t-test and proteins considered significant hits if the Log2(abundance ratio) was > 1 and the -Log10(p-value) was > 1.3, which are indicated by the dotted lines. Significant hits with direct involvement in WTA biosynthesis or peptidoglycan biosynthesis are highlighted.

Several studies have demonstrated that expression of *tcaA* is highly upregulated in response to cell wall attacking antibiotics, including teicoplanin (18,23,24). We hypothesised that we might identify further proteins that interact with TcaA under these conditions which mimic when TcaA would normally be expressed. To test this, each co-IP was repeated with the addition of teicoplanin to bacterial cultures for induction of the cell wall stress response. Abundance ratios and significance for each protein were determined through comparisons between each co-IP with teicoplanin and the corresponding co-IP without teicoplanin (Fig. S1, Supplementary Table 2). As seen previously with the co-IP samples prepared without teicoplanin, proteins involved with WTA, PG, LTA biosynthesis were enriched in teicoplanin stressed samples. Upon exposure to cell wall stress using teicoplanin, co-IP revealed an interaction with the major *S. aureus* WTA ligases LcpA/LcpB, and the two-component signalling system responsible for controlling the cell-wall stress stimulon VraS and VraT (Fig. S1, Supplementary Table 2).

To validate the occurrence of direct protein interactions, we used a bacterial adenylate cyclase-based two-hybrid assay (BACTH). Proteins were fused to the T25 or T18 fragments at either the N- or C-terminal and truncated if required to maintain the intracellular location of the tag. Results from all BACTH assays are summarised in Fig. 1C and images of BACTH plates provided in Fig. S2. Using this approach, we confirmed direct interactions between TcaA and several members of WTA biosynthesis machinery, including TarK, TarL, TarG, LcpA, LcpB and LcpC. However, no interaction was identified with TarF and TarH. Interactions were also detected with most of the penicillin binding proteins, such as PBP1, PBP2, PBP2a, PBP3, but not PBP4. Several interactions were confirmed with cell division and protein involved in LTA biosynthesis. This included PknB, FtsH, DltD and FloA. We were also able to confirm an interaction with VraS, but not VraT.

### TcaA binds wall teichoic acid and peptidoglycan

The interaction of TcaA with both late-stage WTA and PG biosynthetic machinery supports a role in WTA ligation and cell envelope biogenesis. The release of WTA into culture supernatant exhibited by *tcaA*-null strains is similar to the phenotype reported for loss of the LCP-family enzymes (13,18,21). This family of enzymes can directly bind both WTA and PG, facilitating WTA ligation onto the C6 hydroxyl group of N-acetylmuramic acid residues in PG (14,17). Given the direct protein-protein interactions exhibited by *S. aureus* LCP enzymes and TcaA, we sought to explore whether TcaA can also directly bind to WTA and PG. To quantify binding, we adapted an assay developed by Ledger *et al* (25) to screen whether the TcaA extracellular domain binds to purified PG and WTA immobilised on 96-well plates. A His-tag specific fluorophore was conjugated to TcaA, LcpA, and GST, with labelled proteins incubated with PG+WTA, PG and WTA. As expected, the extracellular LcpA domain (eLcpA) bound to WTA and PG both singly and in combination, whilst the negative control GST demonstrated minimal binding to all immobilised substrates (Fig. 2). The extracellular TcaA domain (eTcaA) also bound to all substrates, with fluorescence levels similar to eLcpA. This demonstrates that TcaA directly interacts with WTA and PG, supporting direct involvement of TcaA with late-stage WTA biosynthesis.

**Figure 2.**
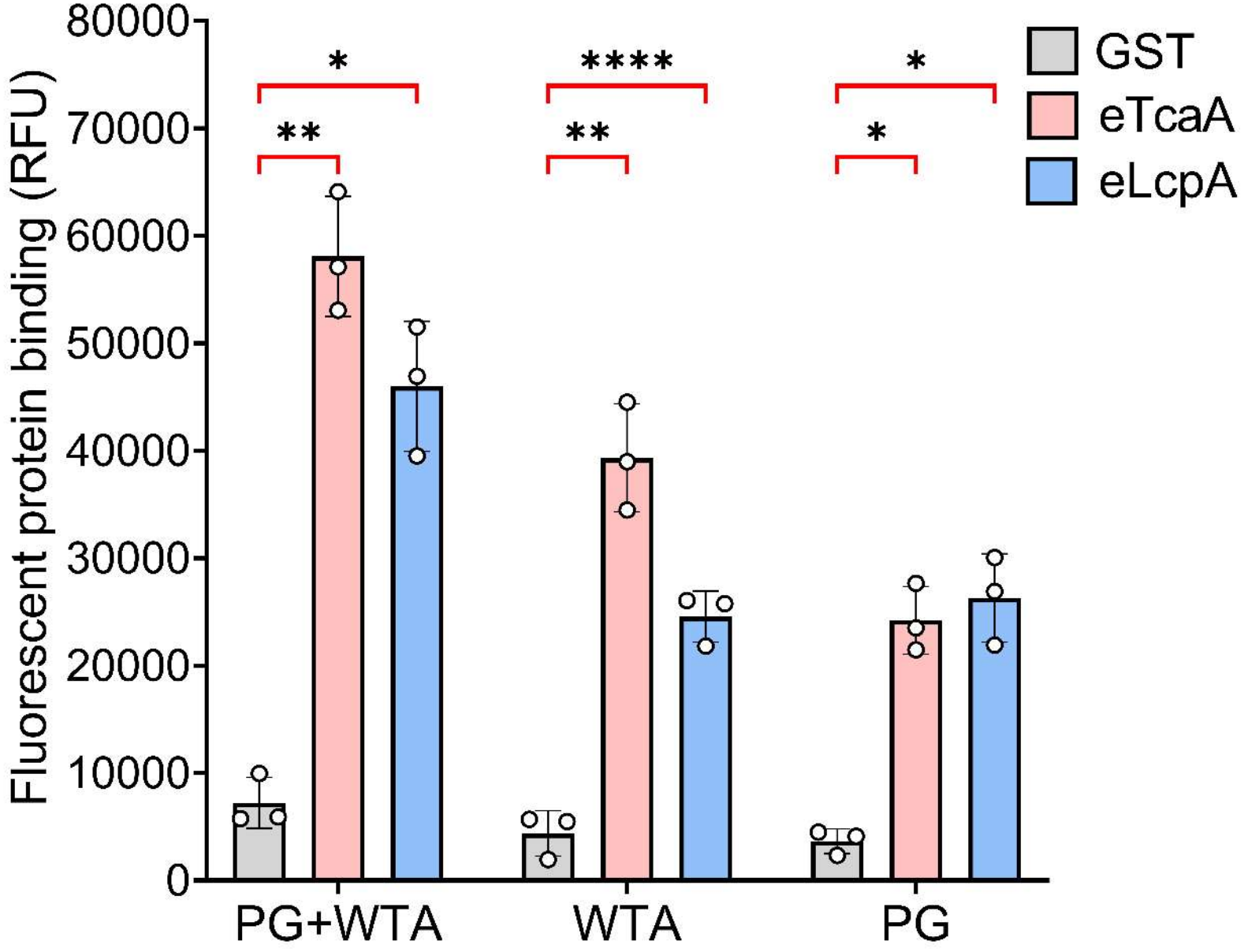
TcaA binds to both *S. aureus* wall teichoic acid and peptidoglycan. Binding of fluorescently labelled proteins to cell wall components derived from *S. aureus* JE2. Each circle represents a separate protein purification with new cell wall material generated for each experiment. Bars indicate the average value, and error bars the standard deviation. Significance calculated as *<0.05, **<0.01, ****<0.0001 by two-way ANOVA with Dunnett’s post-hoc analysis.

### TcaA function is dependent upon magnesium binding

Direct binding of PG and WTA, and a reduction in WTA ligation to the cell envelope when *tcaA* is mutated led us to hypothesize that TcaA is either a novel WTA ligase or supports the function of the LCP enzymes. WTA ligases are magnesium dependent enzymes with two conserved aspartic acid residues responsible for metal coordination (14,17). Structural modelling of TcaA with AlphaFold3 (26) revealed a possible Mg binding site between domains 1 and 2 (Fig. 3A), with residues Asn104, Glu110, Ser196, Asn215 and Phe216 predicted to facilitate binding, and the presence of two aspartic acid residues (Asp103 and 107) creating a negatively charged binding pocket (Fig. 3B). To experimentally validate this, we purified eTcaA, eLcpA and GST in the presence of 1 mM MgCl_2_, removed unbound Mg through dialysis, and quantified the presence of Mg bound to eTcaA. This confirmed that both eTcaA and eLcpA bind to Mg, whilst the negative control GST demonstrated low level binding (Fig. 3C). TcaA and LcpA binding to Mg occurs at a molar ratio of ∼1, indicating each protein associates with one Mg ion as predicted by structural modelling (Fig. 3C). Proteins samples purified in the absence of supplemental Mg demonstrated reduced levels of binding, with detected Mg likely derived from the initial overexpression media, indicating a strong association of Mg with TcaA and LcpA (Fig. 3C). To determine which amino acid residues are required to support Mg binding, we constructed overexpression plasmids where the key amino acids identified during modelling were mutated to alanine. In addition to these site-directed mutants, we also constructed TcaA mutations in Lys102, Asp103, Lys105, Asp107 and Glu110, with these charged residues located in the predicted Mg binding pocket. The mutant TcaA variants were purified and subjected to the same Mg-bind assay. As predicted by modelling, residues Asn104, Glu110 and Phe216 contributed to TcaA Mg-binding and reduced association by 51, 70 and 43% respectively (Fig. 4D). Mutation of Asp107 also reduced Mg-binding by 48%, whilst Lys102, Asp103, Lys105, Glu109, Ser196 and Asn215 had no observable impact on TcaA-Mg association.

**Figure 3.**
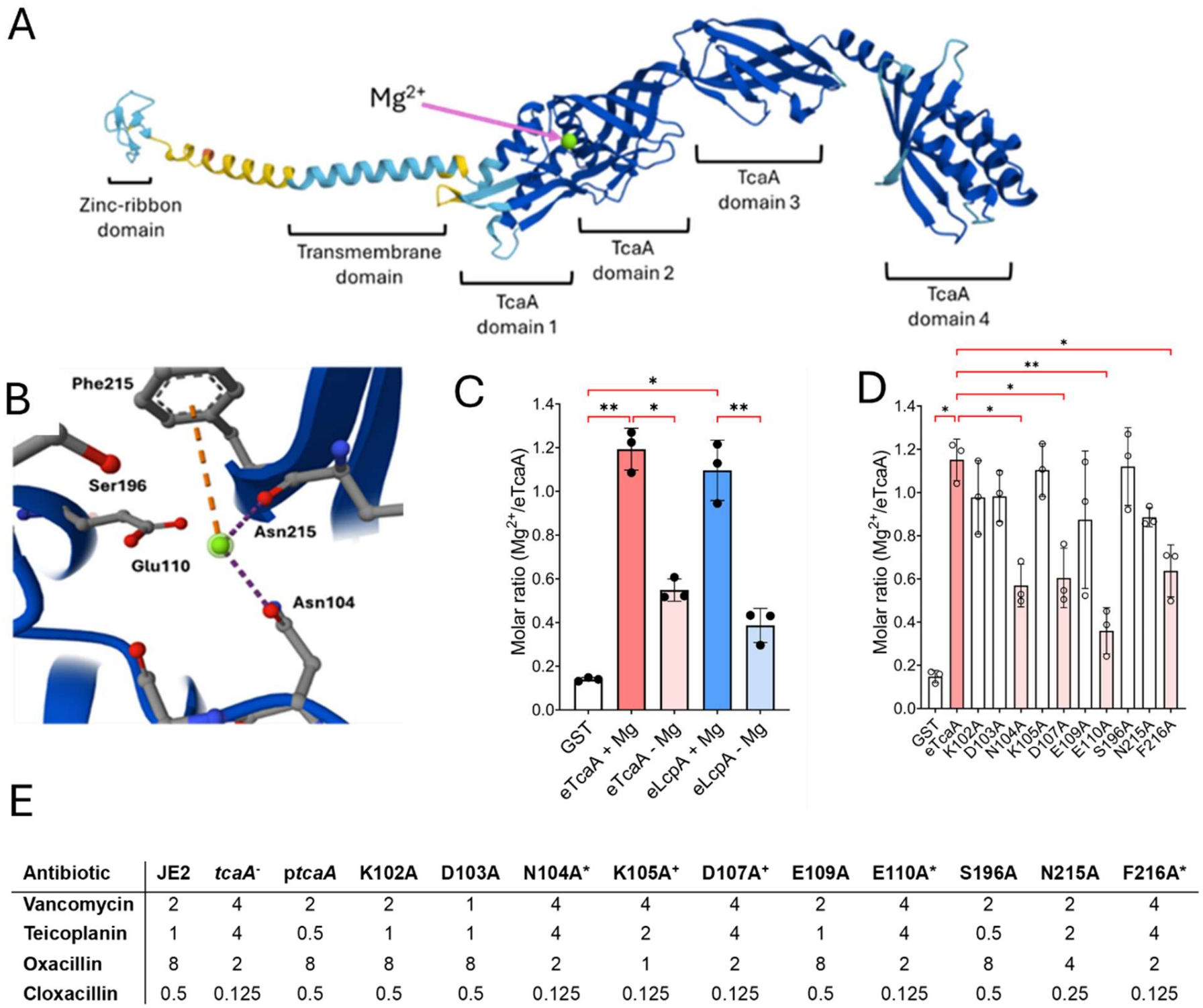
TcaA function is dependent upon magnesium binding. (A) Alphafold3 model of predicted TcaA-Mg complex. (B) Residues implicated in TcaA Mg-binding predicted by Alphafold3. (C) Assessment of eTcaA and eLcpA Mg-binding when purified in the presence (+) and absence (-) of Mg. (D) Mg-binding of TcaA site-directed mutant proteins, bars highlighted in red indicate significant reduction in Mg binding. (E) Complementation with site-directed mutants implicated in Mg-binding increased glycopeptide, and reduced β-lactam resistance. Asterisks (*) denote variants predicted to bind Mg in model, plus (+) symbol indicates residues not predicted to impact Mg binding which demonstrate phenotypic impacts. Each circle in C & D represents a separate experiment with new protein preparations generated for each assay. Bars indicate the average value and error bars the standard deviation. Significance calculated as *<0.05, **<0.01, by one-way ANOVA with Dunnett’s T3 post-hoc analysis.

**Figure 4.**
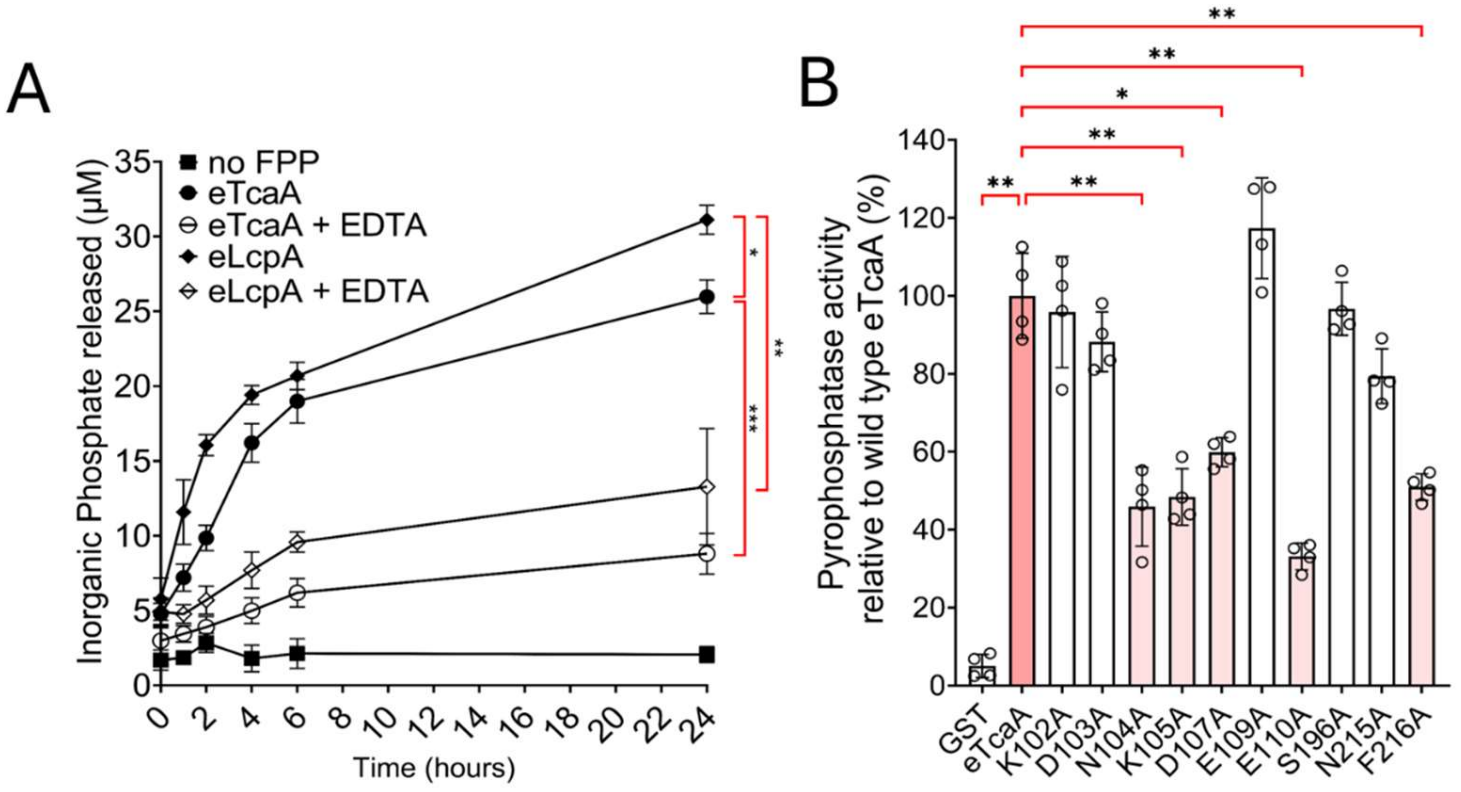
TcaA is a magnesium-dependent pyrophosphatase. (A) Assessment of TcaA and LcpA pyrophosphatase activity with farnesyl-pyrophosphate as a substrate. Data points represent average values of three experiment, with error bars representing the standard deviation. (B) Pyrophosphatase activity of TcaA site-directed mutant variants compared to wild-type. Data points indicate separate experiment with new protein preparations generated for each assay; bars represent average values; and error bars standard deviation. Significance calculated as *<0.05, **<0.01, by two-way ANOVA with Dunnett’s multiple comparison test (A) or one-way ANOVA with Dunnett’s T3 post-hoc analysis (B).

The biological impact of these mutations were tested by generating the same site-directed mutants on our previously constructed complementation plasmid and introducing each into JE2 *tcaA*::tn. Mutations associated with reduced magnesium-binding (Asn104, Asp107, Glu110, and Phe216) phenocopied the loss of *tcaA*, demonstrating increased glycopeptide and reduced β-lactam resistance (Fig. 4E). Complementation with Asn215Ala results in a partial *tcaA* deletion phenotype whereby teicoplanin, oxacillin, and cloxacillin minimum inhibitory concentrations (MIC) are impacted to a lesser extent than the Asn104, Asp107, Glu110, and Phe216 site-directed mutants (Fig. 3E). Residues not implicated in Mg-binding did not display altered MICs, except for Lys105 which demonstrated increased glycopeptide and reduced β-lactam resistance indicating loss of TcaA function (Fig. 3E). TcaA Lys105Ala variants do not impact Mg-binding, indicating this mutation impacts TcaA function in an Mg-independent manner. Together these data demonstrates that Mg-binding of Asn104, Glu110, Asp107 and Phe216 are indispensable to the function of TcaA for correct cell-wall assembly, with multiple amino acid mutations in this pocket leading to phenotypes associated with deletion of *tcaA*.

### TcaA is a pyrophosphatase

Binding of Mg combined with the ability to interact with both PG and WTA supports the hypothesis that TcaA is a previously unidentified WTA ligase. WTA ligases have two enzymatic functions, pyrophosphatase and phosphotransferase activity. Pyrophosphatase activity cleaves the P=P bond on the lipid carrier bound WTA to remove it from the membrane, whilst the phosphotransferase function transfers the liberated WTA onto C6 of N-acetylmuramic acid of peptidoglycan. With most described WTA ligases demonstrating pyrophosphatase activity we assessed whether eTcaA catalyses this reaction. For this we used the lipid precursor farnesyl pyrophosphate (FPP) as a substrate, with release of inorganic phosphate measured to determine pyrophosphatase activity. Both TcaA and LcpA catalysed the release of Pi, whilst the negative control protein GST did not (Fig. 4A-B). Treatment of both TcaA and LcpA mediated reactions with EDTA as a Mg chelator significantly reduced release of Pi from FPP, demonstrating that pyrophosphatase activity of both enzymes is Mg-dependent (Fig. 4A). Similarly, reactions performed in the absence of FPP or the eTcaA and eLcpA domains resulted in minimal phosphate detection, confirming the Pi detected is due to the activity of both enzymes on FPP (Fig. S3).

Given the role of Mg in pyrophosphatase activity of TcaA we next screened the previously constructed site-directed mutant TcaA variants for loss of function. Endpoint pyrophosphatase assays with each TcaA variant revealed that residues implicated with Mg-binding possess reduced pyrophosphatase activity. Asn104, Asp107, Glu110, and Phe216 variants exhibited a 55, 42 67 and 50% reduction in activity respectively, further supporting the role of Mg-binding in TcaA catalysis (Fig. 5B). In concordance with the MIC data (Fig. 4E), TcaA Lys105Ala also demonstrated a 58% reduction in pyrophosphatase activity when compared to wild-type TcaA (Fig. 5B).

**Figure 5.**
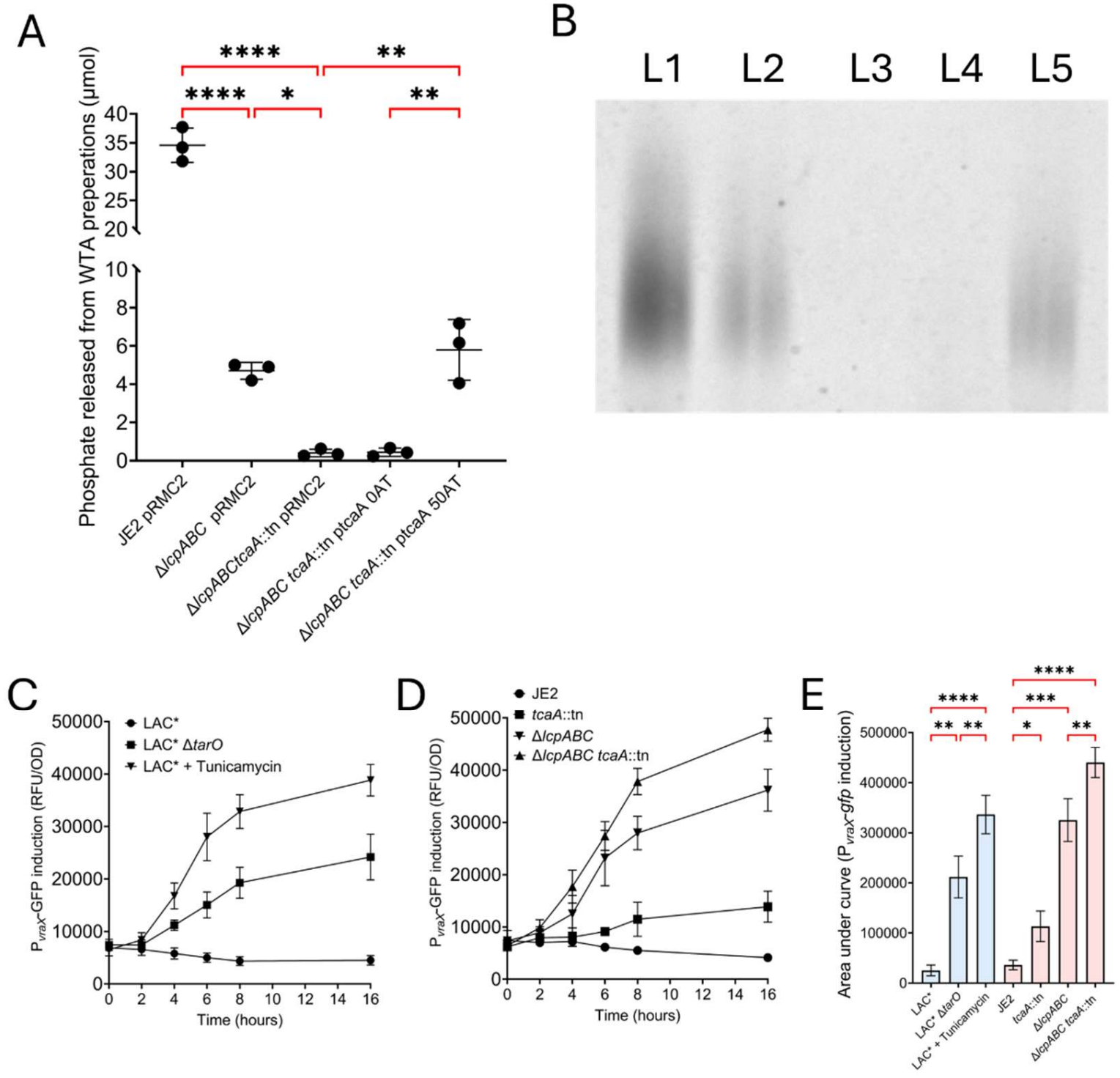
**TcaA and LCP demonstrate synergistic yet independent functions.**A) Phosphate quantification from Δ*lcpABC* and Δ*lcpABC tcaA*::tn mutant strains complemented with p*tcaA* and induced with anhydrotetracycline (AT). B) WTA-PAGE gels confirming quantification assay. L1: JE2 (pRMC2), L2: JE2Δ*lcpABC* (pRMC2), L3: JE2Δ*lcpABC tcaA*::tn (pRMC2), L4: JE2 Δ*lcpABC tcaA*::tn (ptcaA) no induction, and L5: JE2Δ*lcpABC tcaA*::tn (ptcaA) 50ng/µl anhydrotetracycline induction. WTA preparations extracted three times and pooled to give an average for strains tested. C-D) Induction of CWSS using P*_vraX_*-gfp reporter in relevant mutant strains including Δ*tarO*, Δ*lcpABC* and Δ*lcpABC tcaA*::tn. E) Area under curve for P*_vraX_*-gfp induction data presented in C&D. Reporter experiments repeated four times with a minimum of three technical replicates per experiment. Significance calculated as *<0.05, **<0.01, ***<0.001, ****<0.0001 by one-way ANOVA corrected for multiple comparisons with Sidak’s (WTA quantification) or Dunnett’s T3 post-hoc analysis (P*_vraX_*-gfp induction).

### TcaA function is distinct from the LCP-family of enzymes

Whilst the data provided here supports the role of TcaA in *S. aureus* WTA ligation it does not define whether TcaA operates independently of the LCP enzymes. If TcaA function is dependent upon LCP enzymes, loss of TcaA in a Δ*lcpABC* background should have no additional effect on phenotypic changes associated with loss of all LCP enzymes. Whereas if it acts independently but with a similar function, there should be an additive effect on the associated change in phenotype. To distinguish between the role of TcaA and the LCP enzymes, we constructed all combinations *lcpA*, *lcpB* and *lcpC* mutants, and assessed the impact of *tcaA* loss on WTA abundance.

Previous reports indicated that triple deletion of *lcpA*, *lcpB*, and *lcpC* resulted in complete loss of WTA in the cell envelope of MRSA 112 (13,21). Whilst deletion of all LCP enzymes resulted in a severe reduction in *S. aureus* JE2 cell envelope bound WTA, we could still detect WTA through quantification of phosphate content and by polyacrylamide gel-electrophoresis (PAGE) (Fig. 5A-B). Subsequent deletion of *tcaA* in the LCP-null background results in complete loss of residual WTA (Fig. 5A-B). Overexpression of TcaA from the anhydrotetracycline inducible complementation plasmid p*tcaA* partially restores WTA content in the cell envelope (Fig. 5A-B), indicating that TcaA contributes directly to *S. aureus* WTA ligation. Depletion of WTA from the cell envelope induces the cell-wall stress stimulon (CWSS) of *S. aureus* through the VraRS two-component signalling system. To measure the cell-wall stress induced by the loss of the LCP and TcaA enzymes, the mutant strains were transformed with the P*_vraX_*-gfp reporter plasmid to act as a measure of VraRS induction. As previously reported, deletion of *tarO* and treatment with tunicamycin increased P*_vraX_*-*gfp* reporter induction, confirming that depletion of WTA results in activation of the VraRS signalling system and the CWSS (23,27,28) (Fig. 5C&E) . Similarly, deletion of *lcpABC* also increased activation of the CWSS with mutation of *tcaA* resulting in a further increased VraRS induction (Fig. 6D&E). This correlates with the WTA quantification data, with the highest induction of the CWSS stimulon and lowest WTA abundance exhibited by the quadruple *lcpABC*-*tcaA* mutant strain. Furthermore, the same assay performed in single and double LCP mutant combinations revealed that loss of *tcaA* only demonstrates an additive impact on CWSS induction in strains containing a *lcpA* or *lcpB* mutation, whilst loss of *lcpC* does not impact P*_vraX_*-gfp activation (Fig. S4). The additive nature of these phenotypes supports the conclusion that TcaA-dependent WTA ligation is independent of the LCP family of enzymes, representing a novel pathway to WTA ligation under stress.

## DISCUSSION

WTAs are cell-envelope glycopolymers involved in antimicrobial resistance, biofilm formation, and virulence. Given this importance, great strides have been made in characterising the role of the enzymes involved in the WTA biosynthesis pathway, however, our knowledge is incomplete. This was highlighted recently by our group identifying a previously unknown player in *S. aureus* WTA ligation, where loss of *tcaA* resulted in the release of WTA into the extracellular environment (18). In this work we demonstrate that TcaA is a Mg-dependent pyrophosphatase that interacts with late-stage PG/WTA biosynthetic machinery and directly binds to both PG and WTA. We demonstrate that the contribution of TcaA to WTA ligation is independent of the classical LCP enzyme family, either operating as a WTA ligase or supporting the activity of an otherwise unidentified ligase. Whilst this function is LCP-independent, the direct interaction of TcaA with all three LCP-enzymes suggests that these enzymes may work together to perform this essential task.

The *tcaA* gene is part of a three gene locus alongside *tcaB*, encoding a predicted efflux pump; and *tcaR*, encoding a predicted transcriptional regulator (19). Alongside many other genes including *lcpA*, *lcpB* and *lcpC,* the expression of *tcaA* is induced by cell-wall stress through the VraRS two-component signalling network (13,32). This aligns with a role for TcaA in the modification of the cell-envelope through enhanced WTA ligation when the bacteria are under stress. A succession of studies uncovered the role of each LCP enzyme in *S. aureus*, where the inactivation of all three ligases was reported to abolish WTA ligation in strain MSSA 1112 (13). However, in our JE2 (CA-MRSA) genetic background, although deletion of *lcpABC* resulted in reduced WTA ligation to *S. aureus* PG, WTA ligated to the cell envelope was still detected (Fig. 6A-B). Complete abolishment required deletion of *tcaA* in an LCP-null mutant, with overexpression of *tcaA* in the quadruple mutant background (Δ*lcpABC tcaA*::tn) restoring WTA ligation. The reason for this discrepancy between JE2 and MSSA 1112 is currently unclear given that *tcaA* from both strains are identical at the nucleotide level, and suggests a potential regulatory difference between the strains, or perhaps differences in the sensitivity of the WTA quantification methodology used across the studies.

Although we have established a role for TcaA in WTA ligation, all activity presented here occurs within TcaA domains 1 & 2, with the function of IgG-like domain 3, and NTF2-like domain 4, and the intracellular zinc finger domain unexamined in all TcaA studies to date. Similarly, McCallum and colleagues who performed a functional characterisation of TcaA demonstrated that only the first 280 amino acids were required to restore teicoplanin sensitivity in a *tcaA* mutant (20). This aligns with the positioning of residues identified in this study as being critical for magnesium binding (Fig. 3D), pyrophosphatase activity (Fig. 4B), increased glycopeptide resistance, and decreased β-lactam resistance (Fig. 3E). However further work is needed to determine the activity of the other three regions of TcaA, and whether this involves other cell wall remodelling activity in response to stress.

LCP family WTA ligases require aspartic acid to stabilise Mg binding, whilst arginine electrostatic interactions with the pyrophosphate group of lipid-linked WTA are essential for catalytic function (14,17). The identification of two Asp and Lys residues within the predicted TcaA-Mg binding pocket may indicate similar functions for these groups, with Lys residues identified as essential in substrate stabilisation for both pyrophosphatases and phosphotransferases, the two key enzymatic functions of WTA ligases (33–38). The lack of an arginine residue within the identified pyrophosphatase catalytic domain indicates that the mechanism of TcaA mediated WTA-ligation is unique and other partner proteins may be required to mediate the phosphotransferase reaction required to ligate WTA to MurNAc. The interaction of TcaA with components of capsule production and ligation (Cap5M and LcpC) is also of interest in this study however, our wild-type strain JE2 is unencapsulated due to mutations elsewhere in the *cap* locus preventing us from examining this further (33,39). As LcpC can ligate both WTA and capsular polysaccharides to the *S. aureus* cell-envelope, further investigation into the role of TcaA in capsular ligation may yield the same dual-functionality, and explain why this level of redundancy in WTA ligases has been selected for in *S. aureus*.

The importance of WTA to cell envelope synthesis, antimicrobial resistance, virulence, colonisation, and toxicity makes targeting synthesis and ligation of this polymer an excellent target with pleiotropic consequences (6–9,29). While antimicrobials have been developed against the WTA biosynthetic pathway, to date none have made it into clinical practice. With loss of *tcaA* increasing susceptibility of *S. aureus* to β-lactams and depletion of WTA compromising colonisation and virulence, targeted inhibition of this enzyme in conjunction with β-lactam treatment could work synergistically to reduce pathogen load whilst also reducing virulence potential (40). Whilst early-stage WTA biosynthesis is highly conserved amongst Gram positives, late-stage biosynthesis is divergent, leading to the biosynthesis of organism specific glycopolymers with different properties (12,29–31). Here we demonstrate that TcaA is directly involved with late-stage WTA synthesis and insertion into the cell-wall, contributing to cell envelope biogenesis to ensure survival during stress. With the extracellular localisation of the now defined catalytic site of TcaA this present as an attractive target for the rational design of small molecule inhibitors of this system. Whilst many Gram-positive bacteria produce WTA, the TcaA protein is unique to *Staphylococcus* and *Bacillus* species. This would ensure that efforts to inhibit TcaA would result in production of antagonists with a narrow spectrum of action, minimising off-site effects in the host microbiome.

Variation in WTA structure may influence the function of TcaA, with all other *Staphylococcus sp.* and the majority of Bacillus *sp.* synthesizing a poly-glycerol phosphate WTA backbone in comparison to the polyribitol phosphate synthesised by *S. aureus* (30,41). Whether TcaA can bind and ligate polyglycerol containing WTA is yet to be determined. This represents an important avenue of research with the tantalising possibility of TcaA only being relevant for polyribitol WTA ligation, providing another layer of specificity for targeted inhibitor development. Whilst cell envelope biogenesis is one of the most actively researched topics in *S. aureus*, identification of these novel contributors demonstrates that our knowledge is incomplete. Given that the cell envelope is one of the major targets of our antimicrobial arsenal, understanding the contributors to all aspects is critical to development of new antimicrobials or ensuring longevity of our current stockpile.

## MATERIALS AND METHODS

### Bacterial strains, plasmids and oligonucleotides

Bacterial strains and plasmids used in this study are listed in table S3. *S. aureus* strains were routinely maintained on TSA (Difco) with *E. coli* maintained on LBA (Sigma). For protein overexpression *E. coli* strains were cultured in Terrific Broth or autoinduction media (42). When required antibiotics were added at concentrations of 10 µg mL^-1^ for erythromycin and chloramphenicol, 90 µg mL^-1^ kanamycin, and 100 µg mL^-1^ carbenicillin/ampicillin.

### DNA manipulations

Genomic DNA isolation was performed using the GenElute gDNA purification kit (Sigma). Plasmid minipreps and PCR purifications performed with Qiaprep spin mini kit (Qiagen). PCR products for cloning applications amplified with Phusion polymerase (Thermo). Restriction digest, ligations and transformation performed according to standard protocols. Oligonucleotides (Sigma) used in this study can be found in Table S3.

### FLAG-tagged TcaA plasmid construction

Site-directed mutagenesis was used to add a FLAG tag (DYKDDDDK) to wild-type *tcaA* gene in the pRMC2 vector (43,44). PCR amplification was performed using p*tcaA* extracted from Mach 1 *E. coli* as template DNA and with FLAG-*tcaA* F and FLAG-*tcaA* R or *tcaA*-FLAG F and *tcaA*-FLAG R primers (Table S3). The PCR product was checked for a band of the correct size by agarose gel electrophoresis. DpnI was then added, and the PCR product was incubated at 37 °C for 1 hour to remove template DNA. The digested product was then transformed directly into Mach 1 *E. coli*, passaged through *S. aureus* RN4220 and then transformed into *tcaA::*tn via electroporation. Successful mutation was checked by extracting plasmids and sequencing.

### Co-immunoprecipitation

Overnight cultures of strains with the appropriate pRMC2 vector were diluted to an OD600nm of 0.05 in 100 mL fresh TSB with 10µg mL^-1^ chloramphenicol and 200ng mL^-1^ anhydrotetracycline. Strains were grown to an OD600 of 0.5. For Co-IP with teicoplanin induction, strains were then incubated with 10µg/ml teicoplanin, or without as a control, for an additional 1 H at 37°C with shaking. Following incubation, cultures were pelleted at 4000 rpm for 5 mins at 4°C and washed twice in ice-cold PBS. Pellets were resuspended in ice-cold Co-IP lysis buffer (20 mM HEPES pH 7, 200 mM NaCl, 20 mM MgCl, 20 mM KCl, 0.2% Tween20 + 1 EDTA-free PIC tablet per 7 mL buffer) and lysed with 0.1 mm zirconia-silica beads (MP Biomedicals) using a high-speed homogenizer (MP Biomedicals, Fast Prep-24) (two cycles, 6 m/s, 40 s). Samples were then centrifuged at 14,000 x g and the supernatant used immediately for Co-IP assays.

Anti-FLAG® M2 Magnetic Beads (Sigma) were thawed on ice and 50 µL (packed volume) aliquoted to an Eppendorf. Beads were separated on a magnetic rack, washed in 50 mM Tris, 0.15 M NaCl, pH 7.6 (TBS) buffer and equilibrated in Co-IP lysis buffer. Beads were then incubated with 300 µL whole cell lysate diluted to 1 mL in Co-IP lysis buffer overnight at 4°C with rotation. After incubation, beads were separated form liquid with a magnetic rack as the flow through fraction and washed three times in TBS + 0.1% Tween-20. For elution of proteins, beads were resuspended in 125 µL elution buffer (TBS + 150 µg mL^-1^ 3X FLAG peptide) and incubated with rotation at 4°C for 30 minutes. Beads were separated on a magnetic rack and the supernatant collected as the elution fraction. This elution step was repeated, and the fractions combined and concentrated to ∼50 µL using a 0.5 mL 3kDa molecular weight cut-off Vivaspin 500 centrifugal concentrator (Sartorius). Whole cell lysate, flow through, wash and elution fractions were combined with loading dye and analysed by SDS-PAGE and Coomassie staining/western blotting, where appropriate. LC-MS/MS was performed on triplicate biological replicates by Dr Kate Heesom at the University of Bristol proteomics facility. Data was matched against the proteome from *Staphylococcus aureus* (strain USA300) to identify proteins. Confidence in PSM matching was determined using a false discovery rate (FDR) with high and medium confidence determined with an FDR threshold of 1% and 5%, respectively. Statistical significance (p-value) was determined on three independent biological replicates using a t-test. Log_2_ (Abundance ratio) and -Log_10_(p-value) were plotted on a volcano plot for co-IPs with FLAG-*tcaA* (Fig. 1A) or *tcaA*-FLAG (Fig. 1B). Proteins were considered significantly enriched hits if a log_2_(abundance ratio) was > 1 and -log_10_(p-value) was > 1.3.

### Bacterial two-hybrid assay

Each gene of interest was PCR amplified from *S. aureus* JE2 genomic DNA and cloned into a multiple cloning site (MCS) of pKT25, pKNT25, pUT18 and pUT18C plasmids (45), attaching each tag to the N- or C-terminus (Figure 2.1). Plasmids were transformed into DH5α or Mach1 *E. coli* and presence of an insert confirmed using colony PCR and sequencing. A full list of BACTH plasmids and oligonucleotides used in this study is provided in table S3 respectively. Despite attempting cloning through multiple methods, we were unable to clone pUT18C:*lcpA*, pUT18C:*tcaB* and pUT18:*pbp4* and as such these proteins were not included in our assays.

For interaction testing, plasmids were diluted to 15 ng µl^-1^ and 1µl of each plasmid added to BTH101 *E. coli* competent cells. Cells were incubated with plasmids for 30 minutes and heat shocked at 42°C for 1 min 30 seconds. Following heat shock, cells were incubated on ice for 5 mins and 1 mL of LB media added. This was incubated at 37°C with shaking for 1 hour. Cells were then centrifuged at 13,000rpm for 3 mins, resuspended in 100µl and plated on LB plates with 100µg/ml ampicillin and 50µg mL^-1^ kanamycin to select for both plasmids. Plates were incubated at 30°C for 24 hours and colonies were transferred to 3ml LB broth with 100µg/ml ampicillin, 50µg mL^-1^ kanamycin and 1 mM IPTG. Cultures were incubated at 30°C at 180 rpm for 18 H and 10 µL of cultures spotted on to LB agar with 100 µg mL^-1^ ampicillin, 50 µg mL^-1^ kanamycin, 1 mM IPTG and 50 µg mL^-1^ X-Gal. Plates were incubated for 18 H at 30°C and pictures taken with the Syngene G: BOX. For each assay, a positive control strain was spotted on to plates containing the leucine zipper domain of GCN4 inserted into pKT25 and pUT18C plasmids (pKT25:zip and pUT18C:zip). Additionally, a negative control strain containing empty pKT25 and pUT18C was used.

### Overexpression and purification of eTcaA and eLcpA

The extracellular TcaA and LcpA domains were amplified from JE2 using primer pairs PETtcaAF/R and PETlcpAF/R respectively. These fragments were cloned into the IPTG-inducible plasmid pET28A(+) using NdeI/XhoI restriction sites, forming pET*tcaA* and pET*lcpA.* Vectors were transformed into *E. coli* NiCo21 (DE3) and selected for with carbenicillin. For TcaA overexpression, single colonies were selected and cultured in LB broth for 18H at 37°C. Strains were then sub-cultured to an OD600nm of 0.05 in 1L of TB and grown to an OD of 0.6-0.8. Cultures were then cooled to 20°C for 45 minutes and induced with 0.5 mM isopropyl-β-d-thiogalactopyranoside (IPTG). Following 18H of culture at 20°C cell pellets were harvested by centrifugation and stored at -70°C for at least 1 day prior to processing. For soluble LcpA overexpression, single colonies were selected and cultured in LB broth for 18H at 37°C. The following day strains were sub-cultured to an OD600nm of 0.05 in ZYM-5052 autoinduction media and cultured at 37°C for 3H. Cultures were then transferred to 20°C and incubated for a further 18H, before cell pellets were harvested by centrifugation and stored at -70°C.

For purification of soluble TcaA and LcpA immobilised metal ion affinity chromatography (IMAC) followed by size exclusion chromatography was used. Frozen pellets were defrosted and resuspended in lysis buffer consisting of 50 mM Tris-HCl (pH 8.0), 150 mM NaCl, 10 mM Imidazole, 1.2 µg mL^-1^ lysozyme, and a protease inhibitor cocktail (Thermo Scientfic). Pellets were resuspended at 1g of cell paste per 10 mL of lysis buffer. Cells were lysed with a sonic dismembranator with a 15s/15s ON/OFF cycle, samples were stored in ice throughout the sonication process. IMAC was performed using a HiTrap Chelating HP column (Cytiva) charged with NiCl_2_. The column was equilibrated with 5 column volumes (CV) of buffer A containing 50 mM Tris-HCl (pH 8.0), 500 mM NaCl, 20 mM Imidazole, 5mM MgSO_4_.6H_2_0 and 5% (v/v) glycerol with a P1 peristaltic pump (Cytiva). Samples containing TcaA and LcpA were applied to the equilibrated column at 1 mL min^-1^. Soluble TcaA and LcpA were obtained with a stepwise imidazole gradient with washes at concentrations of 20-, 40- and 80-mM imidazole. Samples were then eluted with 3 CV of Buffer A containing 200- and 500-mM imidazole collected at 2.5 mL aliquots. TcaA and LcpA samples were then analysed by sodium dodecyl sulphate-polyacrylamide gel electrophoresis (SDS-PAGE) for homogeneity. Pure samples were pooled and concentrated using a NeoSpin centrifugal concentrator (10kDa cutoff). Concentrated samples were then applied to 16/600 Superdex 75pg column (GE healthcare) and eluted into 20 mM Tris-HCl (pH 8.0), 150 mM NaCl, 5Mm MgSO_4_.6H_2_0. Samples were concentrated, aliquoted, flash frozen in liquid nitrogen, and stored at -70 for use as required. Prior to freezing 5% glycerol was added as a cryoprotectant. After defrosting, samples were resuspended to 2.5 mL in 50 mM Tris-HCl (pH 8.0), 150 mM NaCl, 5 mM MgSO_4_.6H_2_0, and glycerol removed by buffer exchange with a PD-10 column.

### Wall teichoic acid and peptidoglycan preparation

Purified WTA samples were prepared as described previously (46). 20 mL cultures normalised to an OD_600nm_ of 5 were washed with 20 mL 50 mM MES (pH 6.5) (Buffer 1) and resuspended in 15 mL 50 mM MES (pH 6.5) supplemented with 4% SDS (Buffer 2). Samples were boiled for 1 H and centrifuged before being washed twice in 1 mL Buffer 2, once in 1 mL 50 mM MES (pH 6.5) supplemented with 2% NaCl (Buffer 3), and once in 2 mL Buffer 1. The pellet was resuspended in 1 ml 20 mM Tris-HCl pH 8, 0.5% SDS and digested with 20 µg proteinase K for 4 H at 50 °C. The pellet was washed once with 1 mL Buffer 3, three times with 1 mL water, resuspended in 500 µl 0.1 M NaOH and incubated for 16 h at room temperature. After centrifugation, 500 µl supernatant was neutralised with 125 µL 1 M Tris-HCl (pH 7.8). WTA samples were then lyophilised through freeze drying and resuspended in 100 µL of 20 MM Tris-HCl (pH 7.8), with 20 µL aliquots of WTA samples separated on a 20% native polyacrylamide gel by electrophoresis using 0.1 M Tris, 0.1 M Tricine, pH 8.2 running buffer. Gels were then stained with alcian blue (1 mg/ml, 3% acetic acid), destained with 3% acetic acid and imaged using a Gel Doc ChemiDoc Imager (Bio-Rad). For WTA binding assays the samples were lyophilised through freeze drying, weighed, and then normalised to 20 mg mL^-1^ before storage at -70°C.

Purified peptidoglycan was prepared according to the procedure of Ledger et al with minor modifications (25). PG was extracted from 100 mL cultures of TSB of *S. aureus*. Pellets were centrifuged at 4000 × g for 10 min, pooled, transferred to a 50 mL falcon tube and snap frozen in liquid nitrogen. 4% SDS (25 mL) was added to pellets and tubes were boiled in a beaker on a hot plate for 1 h. After cooling, pellets were recovered by centrifugation (4000 × g for 10 min), moved to 2 ml Eppendorf tubes and washed 6 times with 2 mL distilled water (16,000 × g for 3 min). After the final wash, pellets were resuspended in 2 ml 10 mM Tris HCl (pH 7.4) containing 2 mg mL^−1^ pronase (Sigma). Tubes were incubated for 3 h at 60 °C to digest proteins. Samples were then resuspended in 30 mL 4% SDS and boiled for 30 min to inactivate pronase. Pellets were washed 5 times with distilled water and freeze-dried. The freeze-dried cell walls were resuspended in 1 M HCl at 10 mg mL^−1^ and incubated at 37 °C for 5 H to remove WTA from PG by hydrolysis. After recovering PG by centrifugation (16,000 × g for 3 min), pellets were washed 5 times in distilled water, freeze dried, weighed, and resuspended to 20 mg mL^-1^ for binding studies. For samples containing both PG and WTA, this final 1M HCl treatment was omitted to leave WTA bound to sacculi.

### Wall teichoic acid and peptidoglycan binding assay

Purified PG+WTA, PG and WTA were dissolved in water to a concentration of 20 mg mL-1. Samples were diluted to a concentration of 200 ug mL-1, and a 100 uL (20ug) applied to high-binding 96-well plates followed by incubation at 4°C overnight. The following day each well was washed with PBS three times and blocked with 5% bovine serum albumin (BSA) for 2H at 37°C. During this incubation purified TcaA, LcpA and GST were labelled with His-liteOG-488 (AAT bioquest) according to manufacturer’s instructions. Excess dye was removed by desalting using a PD-10 column, with protein concentrations normalised to 100 μM in 10 mM Tris.HCl pH 8.0, 100 mM NaCl, and 2% BSA. BSA was removed and the wells washed with PBS before applying 100μL of TcaA, LcpA and GST to wells containing PG+WTA, PG, or WTA. Samples were incubated at 37°C for 1 H followed by washing with PBS three times. Fluorescence was then measured using a Tecan infinite pro200 plate reader (Ex490/Em530, gain:120).

### Magnesium-binding assay

Purified TcaA, LcpA and GST were buffer exchanged into 20 mM Tris-HCl pH 8.0, 150 mM NaCl using PD-10 desalting columns to remove unbound Mg. Protein samples were normalised to 200 uM and then precipitated with Trichloroacetic acid (TCA) at a final concentration of 7% to liberate bound Mg. Samples were then incubated on ice for 30 minutes, with precipitated protein removed by centrifugation (16000 x g for 15 mins). The supernatant was then used to quantify Mg with a Magnesium Assay Kit (Sigma-MAK507) according to manufacturer’s instructions. Detected Mg was quantified through interpolation of a standard curve generated using MgSO_4_.6H_2_0 as known standards.

### Site-directed mutagenesis

Amino acid residues implicated in TcaA magnesium binding were selected for mutation to alanine. Back-to-back primers were designed to mutate residues K102, D103, N104, K105, D107, E109, E110, S196, N215 and F216 to alanine with oligonucleotide sequences located in Supplementary table 3. Primers K102_F, D103_F, N104_F, and K105_F were paired with primer 102-105_R, D105_F, E109_F, and E110_F paired with 107-110_R, S196_F with 196_R, N215 and F216 with 215-216_R. The TcaA overexpression plasmid (pETTcaA) and complementation plasmid (p*tcaA*) were used as templates to produce linear DNA with contained desired TcaA mutations. Linear DNA was digested with DpnI (Thermo) to remove template DNA and simultaneously phosphorylated with T4 polynucleotide kinase (Thermo) at 37°C for 3 hours. After PCR purification (Qiagen) the phosphorylated DNA and ligated with T4 DNA ligase at 16°C overnight before transformation into *E. coli* DH5α for pETTcaA based or IM08B for p*tcaA* based plasmids. The pETTcaA variants were transformed into *E. coli* BL21 (DE3) Rosetta, and variants overexpressed and purified as described for wild-type TcaA. The p*tcaA* based complementation plasmid were transformed into relevant *S. aureus tcaA*::tn mutants and phenotypically assessed.

### Pyrophosphatase assay

Pyrophosphatase activity of recombinant TcaA and LcpA was measured as performed previously (16,47). For these assays 0.1mM Farnesyl pyrophosphate (Sigma) was used as the substrate in 20mM Tris-HCl (pH 8.0), with 3 μM LcpA/TcaA added for endpoint and 5 μM for kinetic pyrophosphatase assays. Assays were conducted at 37°C, and inorganic phosphate release from FPP was measured using a colorimetric malachite green phosphate assay kit (Sigma MAK307) according to manufacturer’s instructions. Absorbance at 620nm was read using a Tecan infinite pro200. A standard curve was generated with phosphate standards for each assay. Experimental values interpolated through linear regression analysis of the standard curve in GraphPad prism (V10.4.1). For kinetic assays, three independent reactions were sacrificed at indicated time-points to obtain inorganic phosphate values.

### Allelic-exchange and strain construction

Markerless *lcpB* and *lcpC* mutants were constructed using the allelic exchange vector pKOR-mcs (48). For each mutant, two DNA fragments consisting of ∼1000BP upstream/downstream of *lcpB* and *lcpC* genes were amplified with primers DELlcpBA-D and DELlcpCA-D respectively. These products were fused by overlap extension PCR and ligated into pKOR-mcs using the ApaI/KpnI restriction sites introduced on primers A and D, forming suicide plasmids pKORΔ*lcpB* and pKORΔ*lcpC.* Ligation mixtures were transformed into chemically competent *E. coli* IM08B (49), miniprepped, and insertion confirmed by PCR and Sanger sequencing. The *tcaA* mutation was introduced into JE2Δ*lcpA* using φ11 according to standard procedures (50). These suicide vectors were then used to sequentially construct single, double, triple and quadruple mutants using JE2, JE2Δ*lcpA* (51), JE2 *tcaA::*tn (52), JE2Δ*lcpA tcaA::*tn as starting points. After electroporation into the relevant *S. aureus* strain, allelic exchange was induced by temperature shift and plating on anhydrotetracycline according to procedures outlined in (48). For integration of pKORΔ*lcpC* when constructing Δ*lcpABC* and Δ*lcpABC tcaA*::tn strains, strains were plated on 0.1μg mL^-1^ tunicamycin with chloramphenicol, inhibiting TarO to block WTA biosynthesis (53). This reduced accumulation of WTA and minimised the associated fitness cost of pKORΔ*lcpC* insertion into Δ*lcpAB* and Δ*lcpAB tcaA*::tn.

### Wall Teichoic Acid Quantification and visualisation

For quantification of phosphate, freeze-dried WTA samples were dissolved in 200ul of 2M HCl AND boiled at 98°C for 1 h to liberate phosphate from WTA preparations. Samples were then allowed to cool to room temperature and neutralised with 200µl 2M NaOH, with 100µl of 0.5M Tris.HCl (Ph7.5) added to stabilise the pH. As previously used for the pyrophosphatase assay, inorganic phosphate released from the WTA samples was quantified using the malachite green phosphate quantification kit (Sigma) according to manufacturer’s instructions. For visualisation, 20 µl aliquots of WTA samples were separated on a 20% native polyacrylamide gel by electrophoresis using 0.1 M Tris, 0.1 M Tricine, pH 8.2 running buffer (46). Gels were then stained with alcian blue (1 mg ml^−1^, 3% acetic acid) and destained with water. Gels were imaged with a ChemiDoc Gel Imaging System (BioRad) .

### Measurement of cell wall stress (P*_vraX_*-gfp assay)

To measure cell wall stress stimulon induction of *tcaA* and LCP mutants, the pCN34 based P*_vraX_*-gfp reporter plasmid was used as a measure of VraRS activation (8). Relevant strains with plasmid were inoculated into 10 mL cultures to an initial OD600nm of 0.05. Strains were cultured at 37°C with shaking (200 rpm), with 100 μL sampled at defined time points, and dispensed into black clear-bottomed 96-well plates (Costar). Both GFP induction (Ex480/Em520; gain 100) and OD600nm of each sample were measured using a tecan infinite pro200 with the data presented displaying relative fluorescence normalised to the OD600nm of each sample. Tunicamycin added at 2μg mL^-1^ as a positive control whilst P*_vraX_*-gfp transformed into a *vraS*::tn mutant serves as a negative control. Area under the curve calculated in GraphPad Prism (V 10.4.1)

## ACKNOWLEDGMENTS

All authors acknowledge the provision of strain by the Network on Antimicrobial Resistance in *Staphylococcus aureus* (NARSA) Program: under NIAID/NIH Contract number HHSN272200700055C. The pKOR1-mcs plasmid was a gift from Suzan Rooijakkers (Addgene plasmid #181755; http://n2t.net/addgene:181755; RRID:Addgene_181755).This work was supported by Research Ireland Frontier for the Future Program Award (reference: 21/FFP-A/9704), and a Wellcome Trust Discovery Award (ref: 227883/23/Z). The authors would like to thank Professor Simon Foster and all members of the Bristol and Cork based Massey groups for valuable discussions surrounding this project.

## AUTHOR CONTRIBUTIONS STATEMENT

S.F. and N.P. generated and analysed the data, prepared the figures and wrote and edited the manuscript. R.C.M. secured the funding, conceived the underlying idea, wrote and edited the manuscript.

## DATA AVAILIBILITY

The authors confirm that the data supporting the findings of this study are available with the article and supplementary material.

